# Ballistic : Recovering spatial domain trajectories with Optimal Transport

**DOI:** 10.64898/2026.12.10.772842

**Authors:** Lisa Chabrier, Anthony Ozier-Lafontaine, Laura Cantini

## Abstract

**Summary:** Trajectory inference and spatial domain identification are two pillars of spatial transcriptomics analysis, yet they have so far been addressed separately. We present Ballistic, a framework connecting spatially informed cellular trajectories with spatial domains. Ballistic links spatial domains between consecutive time points through unbalanced optimal transport, with a maximum mean discrepancy cost comparing predicted cell-state distributions with target domain expression profiles. Applied to mouse cardiac injury repair (Xenium), Ballistic delineated injury-associated domains with distinct fates, with most transported mass validated by domain composition. Across embryonic stages of mouse organogenesis (Stereo-seq), Ballistic recovered organ continuity and known differentiation events. An interactive dashboard enables exploration of spatial domains, domain transitions and parameter sensitivity.

**Availability and Implementation:** Ballistic is implemented as a standalone Python package, freely available at https://github.com/cantinilab/Ballistic. It is compatible with different spatial transcriptomics technologies. STORIES and SACCELERATOR are trained during the initial analysis (a GPU is recommended). Once their outputs are available, domain transitions are computed rapidly. The interactive dashboard is launched with a simple command and accessed from any web browser. The modular architecture allows state-of-the-art methods to be easily incorporated.

**Supplementary information:** Supplementary data are available online at the journal website. They include a test against a null model, details on the method, data availability and preparation, and detailed justifications of the transitions identified in the Xenium dataset.

## Results

### 1. Introduction

Measuring spatial transcriptomics at different time points provides an opportunity to study how tissue organization evolves over time. Such time-resolved datasets open up the possibility of studying the interplay between cellular dynamics and tissue organisation. However, existing computational approaches have largely addressed these aspects separately, focusing either on the temporal evolution of cellular states or on the spatial organisation of cells within tissues^1,2^.

On the one hand, trajectory inference focuses on the time dimension aiming at reconstructing cellular state transitions over time^2–4^. Recent methods, such as STORIES, leverage both gene expression and spatial coordinates to infer spatially informed cellular trajectories^5^. On the other hand, spatial domain identification methods aim to characterise spatially or functionally homogeneous regions within tissues, providing insights into their organisation and local cellular environments^6–10^. While these two directions are complementary, their connection remains largely unexplored: how do cellular trajectories relate to the evolution and continuity of spatial domains over time? In particular, understanding whether cellular transitions occur within, between, or alongside the remodelling of spatial domains requires going beyond the independent analysis of cellular trajectories and tissue organisation.

Here we present Ballistic, a framework that connects cell trajectories to spatial domains via optimal transport with an Maximum Mean Discrepancy (MMD) cost to quantify similarities between domains across time points. Ballistic combines cell-state predictions from STORIES with spatial domains identified using the consensus approach implemented in SACCELERATOR^10^, and infers their temporal correspondences through optimal transport. Applied to Xenium mouse cardiac injury reparation data^11^, Ballistic identifies two injury-associated domains emerging during inflammation with very different fates: one evolves toward matured scar that merges with the epicardial surface while the other is cleared after inflammation. Applied on a Stereo-seq mouse embryo data^12^, Ballistic tracks compact organs such as the liver across successive stages and recovers differentiation events, including the transition from dermomyotome to skeletal muscle.

### 2. Ballistic infers spatial domain trajectories

Spatial domain analysis captures tissue organization at a single time point but not how it evolves, while cell trajectory inference tracks the temporal progression of single cells without describing how spatially coherent regions persist or remodel. Because tissue development and repair involve coordinated changes in cell states and their local environments, treating these aspects separately gives an incomplete picture. Ballistic addresses this gap by inferring transitions between spatial domains across multiple time points in spatial transcriptomics data.

Ballistic provides an efficient framework to infer spatial domain transitions across time points and an interactive dashboard to explore and analyse domain trajectories. The dashboard displays spatial domains and their compositions (Fig. 1C(c, d)), as well as spatial domain transitions through sankey plots and recapitulative tables (Fig. 1C(a, b)). Beyond visualisation, it allows users to interactively explore the impact of different parameter choices on the inferred domain trajectories, facilitating the interpretation of results and the investigation of alternative patterns of tissue evolution.

**Figure 1.**
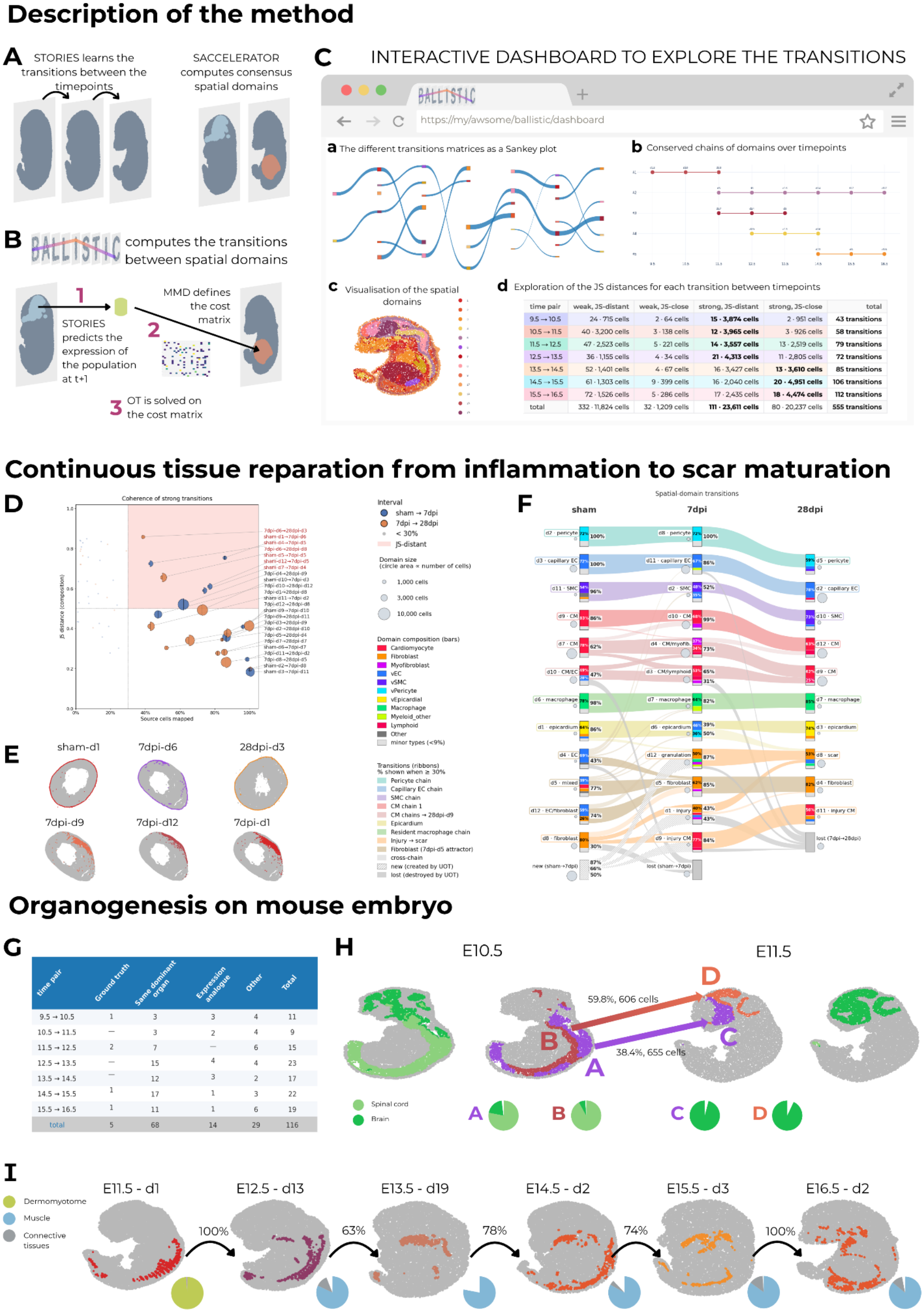
Overview of the Ballistic framework and its application to continuous tissue repair and mouse embryo organogenesis. (A–C) Methodological overview and interactive dashboard. (A) Ballistic takes two primary inputs: STORIES, which learns temporal expression dynamics across timepoints, and SACCELERATOR, which integrates multiple spatial domain detection methods to generate consensus spatial domains. (B) Workflow of Ballistic: (1) STORIES predicts the gene expression profile of a spatial domain at timepoint *t*+1; (2) Maximum Mean Discrepancy (MMD) computes a cost matrix comparing predicted expression profiles against observed spatial domains at *t*+1; (3) Unbalanced Optimal Transport (UOT) solves the cost matrix to infer the inter-timepoint transition matrix. (C) Summary of the visualization dashboard, comprising (1) a Sankey diagram depicting the transition matrix, (2) a view of conserved domain chains spanning more than two domains, (3) spatial domain projections mapped onto the tissue or organism morphology, and (4) a transition classification table incorporating Jensen–Shannon (JS) distance metrics.(D–F) Continuous tissue repair from inflammation to scar maturation. (D) Scatter plot relating transition percentage (x-axis) to JS distance (y-axis), with point size scaled to the number of transitioning cells; the upper-right region highlights high-magnitude, high-JS-distance transitions of primary interest. (E) Spatial mapping of key spatial domains across the regenerating tissue (top : sham-d1 to 7dpi-d6 to 28dpi-d3, bottom : injury domains D1 D9 and D12). (F) Sankey diagram of transitions annotated with cell-type composition and cell proportions.(G–I) Application to mouse embryonic organogenesis. (G) Categorization of major transitions in the mouse embryo (filtered to source domain weights greater than 30%, greater than 100 transitioning cells, and source/target domains containing at least one dominant cell type representing greater than 30% of cells), grouped into ground-truth-validated transitions (ground truth defined accordingly to MOSCOT defined transitions^3^), transitions within the same dominant organ, potentially ambiguous transitions between analogous organs, and other transitions. (H) Longitudinal trajectory from dermomyotome at embryonic day 11.5 (E11.5) to muscle through E16.5, paired with spatial domain projections on embryo sections below. (I) Comparison of E10.5-to-E11.5 transitions involving the spinal cord and brain, together with spatial mappings on embryo sections; absence of the spinal cord at the E11.5 sectioning plane results in spurious assignments of spinal cord domains to brain domains.

Ballistic combines spatially informed cell trajectories inferred by STORIES (Fig. 1A) with consensus spatial domains identified by SACCELERATOR^10^ (Fig. 1B). STORIES learns the potential landscape explaining cell fate trajectories from spatial transcriptomics time snapshots. What makes STORIES particularly suited to our objective is its ability to account for spatial information during trajectory inference and to predict future time points.

SACCELERATOR identifies consensus spatial domains by combining SEDR^6^, spaGCN^7^ and GraphST^8^. Each cell is represented as a three-dimensional vector corresponding to its assigned spatial domain according to each method. The consensus is obtained from applying Latent Class Analysis (LCA) on this representation. Following the authors’ recommendation, each method is configured to identify () domains, where corresponds to the number of cell types present in the tissue section.

To infer transitions between spatial domains at consecutive time points, Ballistic solves an optimal transport problem using a cost matrix based on cell trajectories (Fig. 1A).To compute this cost, we used MMD distances to compare pairs of spatial domains in consecutive time points^13^. The cost to transport domain at time to domain at time is the MMD distance between the distribution of STORIES prediction of with the expression distribution of . Using unbalanced OT allows untransported mass, which can be biologically relevant to model domain apparition or disparition. In addition, it accounts for different numbers of cells at consecutive timepoints (See Supp. note A for details). Finally, Ballistic define a -chain of conserved domains as a group of at least three consecutive domains with more than of their cells transported between each pair of consecutive timepoints.

Ballistic is compatible with different spatial transcriptomics technologies and is available as a standalone Python package on GitHub (https://github.com/cantinilab/Ballistic). STORIES and SACCELERATOR are trained during the initial analysis, which we recommend running on a GPU. Once the required outputs are generated, domain transitions are computed rapidly, and the interactive dashboard can be launched through a simple command and accessed from any web browser. Computational requirements are therefore primarily determined by the underlying STORIES and SACCELERATOR analyses.

### 3. Ballistic tracks spatial domain remodelling during cardiac injury repair

In cardiac tissue repair, inflammation is followed by scar maturation. These successive phases involve different tissue compositions and organizations, and each emerges continuously from the previous one. We therefore asked whether Ballistic could recover these transitions on a temporally resolved Xenium mouse cardiac injury dataset^11^ (See Supp. not B for details on the data preparation). We applied Ballistic to study the transitions between the three time points (sham, 7 days post-injury (7dpi) and 28 days post-injury (28dpi)).

To assess the biological consistency of Ballistic-inferred domain transitions, we compared the cell type composition distance between paired domains with the percentage of source domain cells mapped to the target domain. We define the composition distance as the Jensen–Shannon (JS) distance between domains, and describe domains as JS-close or JS-distant for pairs of clusters with distances under 0.5 or above 0.5 respectively (Fig. 1D).

Ballistic transports domains without using cell type annotation, thus this analysis acts as an independent validation of the results based on cell type annotations. We focused on strong transitions, transporting at least 30% of the source domain to the target domain. Of the 24 transitions carrying at least 30% of their source domain, 17 link JS-close domains, corresponding to 82% of the cells transported in strong transitions, these are coherent transitions between conserved domains (Fig. 1F, top transitions). We propose an interpretation for each JS-distant strong transition (see Supp. table C, Fig. 1E).

Ballistic unbalanced transitions suggest that resident macrophages are not recruited into the injury region. Instead, we see a chain of macrophage domains starting with sham-d6 and going to 7dpi-d7 and 28dpi-d7. Therefore injury macrophages are mostly new. We count three injury domains at 7dpi, (here named D1, D9 and D12, see Fig. 1E) and they contain the highest fractions of “new” cells in 7dpi section (66.3%, 49.6% and 86.5%), versus at most 42% for every other 7dpi domain. Together they receive 45% of all new cells while representing 15% of the 7dpi tissue. Whilst injury domains are mostly new, they also inherit cells from sham. D12 lies at the epicardium of the injury and has the typical composition of an inflammatory granulation tissue: fibroblasts 50.3%, macrophages 15.4%, myofibroblasts 13.8%, other myeloid cells 9.7%. A third of its inherited cells come from the sham epicardium sham-d1, consistent with the involvement of epicardium-derived cells in repair^14^. D1, within the injury, mixes fibroblasts (40.3%) with residual cardiomyocytes (CMs) (13.2%), endothelial cells (11.0%), myofibroblasts (10.7%) and macrophages (8.6%). The trajectory tells us that this injury domain inherited cells almost exclusively from the sham fibroblast domain sham-d8 (accounts for 95% of its inherited cells), consistent with resident fibroblasts being the main source of injury fibroblasts and myofibroblasts. Finally, D9 is composed of 76.8% CMs. D1 and D12 progress to the 28dpi scar maturation domain 28dpi-d8 (named Dscar here), whereas D9 is mapped to 28dpi-d11 (84.0%). According to Ballistic, 94% of the transported cells of these injury domains remain in injury domains Dscar and 28dpi-d11.

### 4. Ballistic tracks spatial domain evolution during mouse organogenesis

Mouse organogenesis mainly occurs from 9 to 16 embryonic days, during which we observe growth, organ morphogenesis and cell differentiation. We applied Ballistic to the MOSTA Stereo-seq atlas of mouse organogenesis^12^ to assess its ability to track the development phases. The MOSTA dataset contains eight time points from E9.5 to E16.5, with one sagittal section per stage (See Supp. not B for details on the data preparation).

For this dataset, we computed the transition matrix between all domains for each pair of consecutive time points, resulting in approximately 3000 transitions. We analysed the 116 high-confidence transitions retained after filtering (see Supp. table D) and capturing the movement of 58.6% of all the cells of the dataset. These transitions can be organized in four groups (Fig. 1G): 5 transitions match known developmental differentiation events and 68 transitions involve the same dominant organ, 14 (12,1%) map expressionally similar organs and are explained by missing organs due to differences in 2D section plans (full list in Supp Table D). Together, 75% (87/116) of major transitions are directly explained by organ conservation, established differentiation, or section-induced transcriptomic substitution. The 29 remaining transitions (25%) represent uncategorized mappings, largely involving poorly defined domains containing several adjacent organs that are not preserved across time points, raising the limitations coming from the spatial domain identification step.

Most of the organ conserving transitions mainly occur between the latest embryonic days when organ phenotypes are stabilised. For instance, more than 85% of the mass of liver domains is continuously transported from E11.5 to E16.5. Earlier liver cells belong to mixed domains whose mass is largely lost in E10.5 to E11.5 transition, coherent with the fact that around E10.5–E12.5 the fetal liver undergo an important phenotypic transition by being colonised by hematopoietic progenitors and becoming the main site of erythropoiesis^15^.

Differences in 2D section plans can be observed in the case of spinal cord domains, present in sections E10.5, E13.5, E15.5, and E16.5 and preserved between consecutive time points, and absent from sections E11.5 and E12.5. Thus the two spinal cord domains at E10.5 are transported into two brain domains at E11.5 (Fig. 1H), at the expense of the E10.5 brain domain that is split into E11.5 sclerotome(36.4%), urogenital/GI (18%), and branchial arc (11%) domains.

The complete transition of the E11.5 dermomyotome domain into an E12.5 muscle domain, whose mass is transported to E16.5 along muscle spatial domains (Fig. 1I), belongs to the known differentiation events, it corresponds to the differentiation of somitic dermomyotome into skeletal muscle^16^.

### 5. Conclusion

Ballistic bridges a crucial gap between two complementary yet largely disconnected directions in spatial transcriptomics, namely cell trajectory inference and spatial domain analysis. Spatial transcriptomic analysis is a new and fast evolving field, making the choice of underlying methods particularly important. Spatial domain identification remains challenging, as domain definitions are not unequivocal and no single method consistently outperforms others across technologies, tissues and biological contexts. Similarly, cell trajectory inference remains an active research area, with current methods still facing limitations in reconstructing cellular dynamics. Recognising that both tasks will continue to benefit from methodological advances, Ballistic was designed with a modular architecture that allows new state-of-the-art methods to be readily incorporated. By connecting cellular trajectories with the temporal evolution of spatial domains, Ballistic provides a framework for investigating coordinated tissue organisation over time and opens new avenues for the analysis of spatial domain trajectories.

## Authors’ contributions

LCH and LC conceived the study. LCH developed the tool Ballistic. LCH and AOL performed the computational experiments. LC supervised and acquired funding for the project. LCH, AOL and LC wrote the manuscript. All authors have read, edited, and approved the submission of the manuscript.

## Acknowledgements

We acknowledge Deborah Philipps for the administrative support. We thank Khachatur Dallakyan for testing the package.

