## Supplementary material for "Ballistic : Recovering spatial domain trajectories with Optimal Transport": Supp text

### Supplementary materials

#### A - Formulation of the MMD cost and the optimal transport problem

##### Optimal transport

Optimal Transport (OT) is a mathematical framework to compare distributions by finding the optimal coupling between two distributions with respect to a transport cost [Monge]. Given two discrete probability measures $P$ and $P'$ corresponding to two sets of observations defined as

$$P = \sum_{i=1}^{D} a_i \delta_{x_i} \quad \text{and} \quad P' = \sum_{j=1}^{D'} b_j \delta_{x'_j},$$

where $x_i \in \mathcal{X}$ and $x'_j \in \mathcal{X}'$ are observations from $P$ and $P'$ respectively, and $a \in \mathbb{R}_+^{D}$ *and* $b \in \mathbb{R}_+^{D'}$ are their positive probability weights that sum to one. A coupling between $P$ and $P'$ is a matrix $\mathbf{\Pi} \in \mathbb{R}_+^{D \times D'}$, where $\Pi_{i,j}$ represents the amount of probability mass transported from $x_i$ to $x'_j$. The set of all couplings with marginals $\mathbf{a}$ and $\mathbf{b}$, also called the transport polytope is

$$\Pi(\mathbf{a}, \mathbf{b}) = \left\{ \mathbf{\Pi} \in \mathbb{R}_+^{D \times D'} : \sum_{j} \Pi_{ij} = a_i, \ \sum_{i} \Pi_{ij} = b_j \right\}.$$

The transportation cost is defined by a function $c : \mathcal{X} \times \mathcal{X}' \to \mathbb{R}$ measuring the effort needed to move probability mass between points $x_i$ and $x'_j$, which defines the geometry of the transport plan and determines the observations that will be coupled. The cost matrix associated to the cost is $\mathbf{C} \in \mathbb{R}^{D \times D'}$ where $C_{ij} = c(x_i, x'_j)$. Then the entropically regularized optimal transport is :

$$\mathrm{OT}_{\mathbf{C}}^{\varepsilon}(\mu, \nu) = \min_{\mathbf{\Pi} \in \Pi(\mathbf{a}, \mathbf{b})} \langle \mathbf{C}, \mathbf{\Pi} \rangle - \varepsilon H(\mathbf{\Pi})$$

where $H(\mathbf{\Pi}) = -\sum_{i,j} \Pi_{ij} (\log \Pi_{ij} - 1)$ is the entropy term that helps regularizing the problem and makes it computationally tractable, and $\varepsilon > 0$ controls the strength of the regularization. This problem is $\varepsilon$-strongly convex, ensuring a unique optimal coupling. To find this solution, the dual formulation of this problem is :

$$\max_{\mathbf{f}, \mathbf{g}} \langle \mathbf{f}, \mathbf{a} \rangle + \langle \mathbf{g}, \mathbf{b} \rangle - \varepsilon \langle e^{\mathbf{f}/\varepsilon}, \mathbf{K} e^{\mathbf{g}/\varepsilon} \rangle,$$

where $\mathbf{f} \in \mathbb{R}^{D}$ and $\mathbf{g} \in \mathbb{R}^{D'}$ are the dual potentials associated with the two marginal constraints and $\mathbf{K} = e^{-\mathbf{C}/\varepsilon}$ is the Gibbs kernel associated with the cost function $c$. We then apply the Sinkhorn algorithm and the resulting coupling is obtained via

$$\Pi^{\star}_{i,j} = \exp\left(\frac{f_i + g_j - C_{ij}}{\varepsilon}\right).$$

#### Transport problem between spatial domains

To solve the Unbalanced Optimal Transport (UOT) problem transporting $D$ domains at time $t$ to $D'$ domains at time $t+1$, we need to define a cost matrix $C \in \mathbb{R}^{D \times D'}$. The output of UOT is a pairing $\Pi \in \mathbb{R}^{D \times D'}$ corresponding to the joint distribution between the two marginal distributions of the mass of the two groups of domains. To allow lost mass, the marginals are normalized by the total mass of the source domains $D$:

$$a_d = \frac{n_d}{\sum_e n_e}, \quad b_{d'} = \frac{n_{d'}}{\sum_e n_e},$$

where $n_d$ is the number of cells of domain $d$ . The UOT relaxes both marginal constraints with Kullback–Leibler penalties to find the optimal joint distribution $\mathbf{\Pi}^{\star}$ :

$$\mathbf{\Pi}^{\star} = \arg\min_{\mathbf{\Pi} \geq 0} \ \langle \mathbf{\Pi}, C \rangle + \varepsilon\, \mathrm{KL}(\mathbf{\Pi} \| ab^{\top}) + \rho\, \mathrm{KL}(\mathbf{\Pi}\mathbf{1} \| a) + \rho\, \mathrm{KL}(\mathbf{\Pi}^{\top}\mathbf{1} \| b).$$

#### Cost matrix

The cost between a source domain $d$ at time $t$ and a target domain $d'$ ' at time $t+1$ is the biased squared maximum mean discrepancy ($\mathrm{MMD}^2$) with a Gaussian kernel[13]. We use the biased estimator, which is non-negative by construction and has lower variance at these sample sizes (note that the biased estimator can be negative precisely for near-identical domains). It is computed between random subsamplings of $n = 128$ of the STORIES predictions of the cells in $d$, $\hat{X}_d = \{x_1, \ldots, x_n\}$ and the expression vectors of $d'$, $\hat{X}_{d'} = \{x'_1, \ldots, x'_n\}$. The Gaussian kernel bandwidth is set as the median heuristic computed on a subsample of 512 cells per spatial domain :

$$\sigma = \mathrm{median}\{\|x - x'\|_2 : x \neq x',\ x, x' \in X_d \times X_{d'}\},$$

so that we have $k(x, x') = \exp\left(-\frac{\|x - x'\|^2}{2\sigma^2}\right)$, and the $\mathrm{MMD}^2$ :

$$\mathrm{MMD}^2(X_d, X_{d'}) = \frac{1}{n^2}\left(\sum_{i,j} k(x_i, x_j) - 2\sum_{i,j'} k(x_i, x_{j'}) + \sum_{i',j'} k(x_{i'}, x_{j'})\right).$$

Since the $\mathrm{MMD}^2$ estimate can be slightly negative for near-identical domains, we clamp the cost matrix at zero. The resulting optimal transport cost matrix $C$ is defined as a maximum $C_{d,d'} = \max\left(0, \mathrm{MMD}^2(\hat{X}_d, \hat{X}_{d'})\right)$. The cost $C_{d,d'}$ is small when the predicted cells from $d$ land in the region of the embedding occupied by the real cells of $d'$.

##### Implementation details

In practice, the cost is first normalized by its median positive value, $C = C/m$ where $m = median(C_{d,d'} > 0)$, so that the entropic regularization is scale-invariant. We use $\varepsilon = 0.05$ and $\rho = 0.5$, solved by a log-domain Sinkhorn-KL fixed-point iteration (implemented in numpy). The solution is then rescaled so that no domain transports more than its available mass $\Pi 1 \leq a$ and no domain receives more than the observed target population $\Pi^T 1 \leq b$.

##### Transition matrix

The transition matrix is the row-normalized coupling,

$$T_{d,d'} = \frac{\Pi^{\star}_{d,d'}}{a_d}$$

i.e. the probability that a cell of domain $d$ at time $t$ transitions to domain $d'$ at time $t+1$. We then add an explicit lost-mass column to $T$ defined as :

$$\ell_d = 1 - \sum_{d'} T_{dd'}$$

such that each line of the new matrix $\bar{T}d$ is defined as the concatenation of the line $T_d$ and the lost proportion $\ell_d$. To obtain the number of transported cells instead of their proportion, we define $\tilde{T}_{d,d'} = \bar{T}_{d,d'} n_d$. In practice, rounding effects can result in negative values of $\ell_d$, in such cases, we set $\ell_d = 0$.

##### Test against null model for transitions

To test whether the inferred transitions could arise by chance, we built a null model in which, for each transition, source domain cells are sampled from the whole slice rather than from within the domain, and the transition matrix is then computed exactly as before. For both the real and null models, we plotted the proportion of source domains having at least one transition above a given threshold, as a function of that threshold, with the null curve averaged over 100 replicates. Comparing the areas under these curves tests whether spatial domains evolve into specific domains more consistently than random groups of cells. We observe that transitions computed with Ballistic are systematically more consistent than those of the null model.

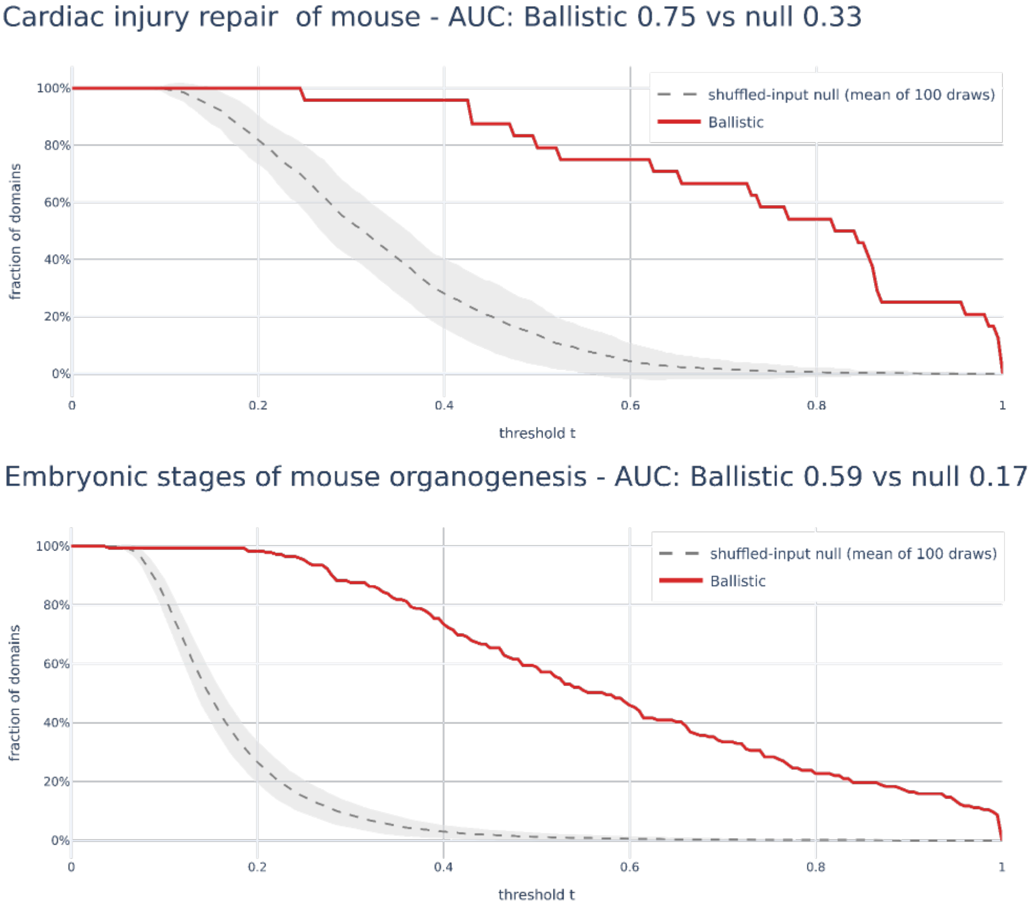


#### Jensen-Shannon composition distances

Each spatial domain $d$ is represented by its composition vector $p_d \in [0,1]^K$. This vector holds the fraction of the domain's cells assigned to each of the K annotated cell types, with a fraction of zero for absent types. For a transition from a source domain $d$ at time $t$ to a target domain $d'$ at time $t+1$, we compute the Jensen–Shannon (JS) distance between their compositions:

$$JS(p_d, p_{d'}) = \sqrt{\frac{1}{2}\, KL(p_d \| m) + \frac{1}{2}\, KL(p_{d'} \| m)},$$

where $m = 1/2(p_d + p_{d'})$ and $KL(p \| q) = \sum_k p_k log_2(p_k/q_k)$ is the Kullback–Leibler divergence. The JS distance is symmetric, ranges from 0 (identical compositions) to 1 (no shared cell type) and remains defined when a cell type is absent from one domain. It was computed with scipy.spatial.distance.jensenshannon (base=2).

### B - Data availability and preparation

The Xenium spatiotemporal dataset of a mouse heart recovering from an injury was loaded from the Gene Expression Omnibus under accession number GSE280376. Samples corresponding to sham section 2, 7dpi section 3 and 28dpi section 3 were selected as the visually most conserved section. Spatial domains and trajectories were computed from the 50 first PCs obtained from running a PCA on the counts data. The MOSTA dataset was obtained from STOMICS database ( https://db.cngb.org/stomics/mosta/), dataset was preprocessed as in STORIES, the spatial domains and trajectories were computed over HARMONY embeddings. Sections were subsampled to 10,000 cells, except for E9.5 that has only 5,870 cells. Each section was partitioned into 12 to 27 spatial domains.

### C - The JS-distant transitions in cardiac injury dataset

| Transition | Argument |
| --- | --- |
| sham-d1 to 7dpi-d6 (JS = 0.75)<br><br>7dpi-d6 to 28dpi-d3 (JS = 0.86) | This transition corresponds to the conservation of epicardial domains over time (Fig. 1E and 1F) with high JS scores due to annotation issues. Indeed, epicardial cell type is quasi absent from 7dpi section, with 18 cells, compared with 695 in sham and 584 at 28dpi. Cells in the epicardium domain 7dpi-d6 are instead annotated as endothelial cells (ECs, 45.7%) and pericytes (36.1%), which drastically increases the JS distance in both transitions. |
| Three other JS-distant transitions all target fibroblast domain 7dpi-d5.<br><br>sham d4 to 7dpi-d5 (JS=0.73)<br><br>sham-d5 to 7dpi-d5 (JS=0.61)<br><br>sham-d12 to 7dpi-d5 (JS=0.59) | The three transitions originate from small sham domains (673, 917 and 635 cells respectively) that mix ECs and fibroblasts and have no clear counterpart at 7dpi, and the target domain 7dpi-d5 is a fibroblast domain. These transitions carry 2% of all cells and should be interpreted with caution. |
| sham-d7 to 7dpi-d4 (JS=0.52)<br><br>7dpi-d4 to 28dpi-d9 (JS=0.49) | This chain starts and ends with two CM domains (sham-d7, 28dpi-d9), the intermediate domain 7dpi-d4 seems to be a CM domain infiltrated with myofibroblasts ( 34.1% of CMs and 36.5% of myofibroblasts cells), consistent with myofibroblasts infiltration in the tissue during inflammation. s (sham-d7, 28dpi-d9), the intermediate domain 7dpi-d4 seems to be a CM domain infiltrated with myofibroblasts ( 34.1% of CMs and 36.5% of myofibroblasts cells), consistent with myofibroblasts infiltration in the tissue during inflammation. |
| 7dpi-d6 to 28dpi-d8 (Dscar) (JS=0.66) | Cells from healthy epicardial domain 7dpi-d6 also contribute to domain 28dpi-d8, consistent with the epicardium covering the lesion and contributing to its repair. |

### D - The analysis of transitions in mouse organogenesis

#### Filtering the transitions

To evaluate the global reliability of the inferred trajectories, we filtered all 137 domain-to-domain transitions transporting more than 30% of the mass of the source domain, to retain high-confidence events. These high-confidence events are defined as transitions involving $> 100$ cells, and connecting domains with a clear dominant organ identity ($> 30\%$ of cells belonging to a single organ annotation). This filtering left 116 major transitions (Fig.1G), capturing the movement of 58.6% of all the cells of the dataset.

#### Define Expression analogue organs

We were interested in organs that might be analogous in expression space. To explore this, we considered the centroid distances in PCA space of these organs, and detected some pairs with very close centroides, that happened to be absent in some timepoints. In this table, we present the different analogous pairs used in the table in Fig1G.

| Organ pair | Percentile rank of the centroid distance * | UMAP |
| --- | --- | --- |
| GI tract ↔ Lung | 99.37 | 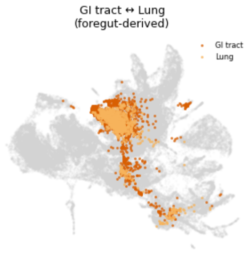 |
| Brain ↔ Spinal cord | 98.52 | 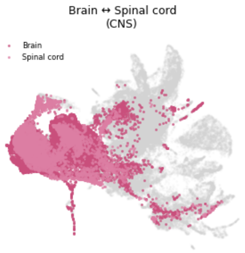 |

* Percentile rank of the centroid distance is defined as the percentile rank of that pair's centroid distance among all organ-pair centroid distances, i.e. the fraction of the 946 pairs whose centroids are farther apart (100 = closest pair, 50 = median).
